# Altered matrix properties in *Copb2^+/-^* mouse model of juvenile osteoporosis

**DOI:** 10.64898/2026.12.23.776470

**Authors:** Ashley Hirt, Lin Zong, Elizabeth S. Montagnino, Wikum Bandara, D. Nicole Meyers, Ava S. Berrier, Emily C. Busse, Yuqing Chen, Joseph M. Sliepka, Cole Kuzawa, I-Wen Song, Lindsay C. Burrage, Catherine G. Ambrose, Rachel Surowiec, Brendan Lee, Ronit Marom

**Affiliations:** Department of Molecular and Human Genetics, Baylor College of Medicine, Houston, TX; Department of Materials Engineering, Purdue University, West Lafayette, IN; Weldon School of Biomedical Engineering, Purdue University, Indianapolis, IN; Department of Orthopaedic Surgery, McGovern Medical School at UT Health, Houston, TX

**Keywords:** COPI complex, *COPB2*, juvenile osteoporosis, osteogenesis imperfecta, extracellular matrix, TGFβ signaling

## Abstract

The coat protein complex I (COPI) functions as part of the secretory pathway that plays an essential role in osteogenesis. This complex transports cargo between the endoplasmic reticulum and Golgi complex, and within the Golgi complex. Secretory pathway defects have been implicated in skeletal dysplasia, including bone fragility. We have previously reported heterozygous, loss-of-function variants in *COPB2*, encoding a COPI subunit, in individuals with osteoporosis, recurrent fractures, and developmental delay. The *Copb2^+/-^* mouse model was thus developed to better understand the mechanism of bone fragility in *COPB2* haploinsufficiency. Here, we show biomechanical testing of *Copb2^+/-^* mouse femurs by 3-point bending demonstrated decreased ultimate load and stiffness, indicating reduced bone strength and mechanical competence. Raman spectroscopy revealed decreased collagen content and reduced mineralization-to-collagen ratio in *Copb2*^+/-^ mutants, supporting a collagen secretion defect that alters extracellular matrix (ECM) properties. To study the molecular consequences downstream of altered matrix quality, we performed bulk RNA sequencing in *Copb2*^+/-^ mouse femurs. This analysis identified dysregulation of genes related to collagen fibril organization, ossification, and matrix deposition. The findings were compared to previously published transcriptomic data in osteogenesis imperfecta (OI) mouse models that are characterized by qualitative and quantitative collagen defects. Interestingly, although they are phenotypically distinguishable, we found significant overlap between *Copb2*^+/-^ and osteogenesis imperfecta transcriptomes. Shared disrupted pathways, including upregulation of SMAD binding and TGF-beta signaling, point to common pathological mechanisms. In summary, *COPB2* haploinsufficiency is associated with abnormal bone ECM quality and transcriptomic alterations leading to the bone fragility. This study highlights the COPI complex as indispensable for skeletal development and provides a framework for understanding how defects in the secretory pathway contribute to skeletal disease.

**Lay Summary:** The secretory pathway is essential for skeletal development, yet the mechanisms by which defects in intracellular protein trafficking lead to bone fragility remain poorly understood. Using a mouse model of *COPB2* haploinsufficiency, we demonstrate that impaired COPI-mediated trafficking compromises bone strength, disrupts extracellular matrix organization, and alters bone composition. Gene expression profiling further revealed dysregulation of pathways involved in matrix organization and bone formation, with notable overlap with osteogenesis imperfecta. These findings establish COPB2 as a critical regulator of bone matrix quality and provide new insights into how secretory pathway dysfunction contributes to skeletal disease.

## Introduction

Childhood-onset bone fragility disorders, including osteogenesis imperfecta (OI) and juvenile osteoporosis, are associated with significant morbidity due to high risk of fractures, pain and physical disability. Early diagnosis and treatment are crucial, given the long-term effects on bone shape, growth and peak bone mass^(1)^. However, the diagnostic workup and choice of treatment are hindered by the genetic heterogeneity and broad clinical variability within this group of disorders^(1,2)^. At the tissue level, the architecture, composition, and mechanical properties of the bone extracellular matrix (ECM) are key determinants of bone strength^(3–5)^. Osteoblasts secrete abundant ECM proteins, including collagens, glycoproteins, proteoglycans and glycosaminoglycans (GAG) that support bone formation and bone strength^(6,7)^. The integrity of the secretory pathway, responsible for the sorting, modification and secretion of ECM proteins, is therefore tightly linked to ECM quality ^(3,7,8)^. Within the secretory pathway, COPI (coatomer complex I) coated vesicles facilitate the transport of proteins and membranes between the endoplasmic reticulum (ER) and Golgi complex and within the Golgi cisterna^(9–13)^. Clinically, COPI disorders present in childhood with variable phenotypes, including developmental delay, immunodeficiency, osteopenia and bone fragility^(3,14,15)^. We previously reported pathogenic variants in *COPB2*, encoding a subunit of the COPI coat, in children with juvenile osteoporosis and recurrent fractures^(16)^ (also known as OPDD, osteoporosis, childhood- or juvenile-onset, with developmental delay, OMIM #619884). Similarly, *Copb2* haploinsufficiency in mice resulted in low bone mass^(16)^. Further, the secretion of procollagen, the most abundant protein in the ECM, was delayed in COPB2-depleted cells and in *copb2*-null zebrafish embryos ^(16)^. However, the specific functions of COPB2 and the COPI complex during bone development remain poorly defined, limiting our ability to understand how the secretory pathway regulates bone health and contributes to skeletal disease. Here, we comprehensively characterized the skeletal phenotype of the *Copb2*-haploinsufficient mouse model. Our data demonstrate that *Copb2* loss-of-function alters the organization and quality of the ECM in bone, resulting in reduced bone strength and mimicking the osteoporosis that is seen in human patients. Transcriptomic analysis reveals shared pathways between OI and *COPB2* haploinsufficiency, suggesting common pathological mechanisms underlying the bone fragility.

## Methods

### Study approval

Mice were housed in the Baylor College of Medicine Animal Vivarium, and all procedures were approved by the Institutional Animal Care and Use Committee (IACUC) at Baylor College of Medicine.

### Animal model

The *Copb2* knockout mouse model was generated using CRISPR/Cas9 technology, as previously described^(16)^. Phenotypic analysis was performed using mice that are heterozygous for the *Copb2* deletion, or their wild-type littermates. Previous study by micro-CT analysis showed that both males and females had low bone mass, with females more severely affected^(16)^. Therefore, in this work, only females were studied. Mice were euthanized, and tissues were collected for analysis at 2 months of age. The investigators were blinded to genotype in the biomechanical, Raman spectroscopy, and imaging analyses.

### Biomechanical testing

Femurs were collected from 2-month-old euthanized mice, stripped of soft tissues, wrapped in saline-soaked gauze, and frozen at –20°C until analyses were performed. On the day of testing, femurs were thawed to room temperature in their gauze, which was rehydrated with saline, and were kept wet until testing. The femurs were tested to failure in three-point bending at a rate of 0.05mm/sec and were oriented in the test fixture such that the anterior surface was in compression and the posterior surface in tension, with the loading anvil centered at the mid-diaphysis (50% of femur length). Femurs were tested wet at room temperature using displacement mode with an Instron 5848 microtester (Instron Inc., Norwood MA). The test fixture span was kept constant at 6.01 mm. A preload of 1N was applied to each specimen before loading to failure. A 100N load cell was used to collect data, and load and displacement data were captured at a rate of 40Hz by using BLUEHILL Software (Instron 5848). The maximum load was determined by finding the highest load value recorded before the specimen fractured. The region of the load-displacement curve between 1N and the maximum load was separated into 5 segments and the fitted line of the segment with the greatest slope was defined as the stiffness. A line representing 10% degradation of this stiffness was used to define the yield point. The elastic region was identified as the region from the completion of the preload to the yield point. The post-yield region was identified as the region from the yield point until point of specimen fracture. Using a trapezoidal numerical integration method, the work to fracture was calculated as the area under the load-displacement curve. The cross-sectional geometry of each bone, as determined by micro-CT analysis, was used to convert the maximum load and stiffness data into ultimate stress and elastic modulus values using beam theory.

### Bone histomorphometry

Calcein (250 μg i.p.) was injected 7 days prior to euthanasia and alizarin red (800 μg i.p.) was injected 2 days before euthanasia (euthanasia performed at age 2 months). Spines were fixed in 10% formalin for 48 hours. Fixed spine samples were embedded in methylmethacrylate and sectioned at 5 mm with tungsten carbide blades. The sections were deplastified with 2-methoxyethyl acetate. Von Kossa staining was performed to visualize mineralized tissue. Trichrome staining and tartrate-resistant acid phosphatase staining were performed for visualizing osteoblasts and osteoclasts, respectively. An unstained section was used for the measurement of dynamic parameters via calcein and alizarin red double labeling. Results were quantified with the Bioquant Osteo 2014 Image Analysis System.

### Picrosirius red staining

Fixed spines were plastic embedded and sectioned as described for bone histomorphometry. Samples were deplastified and stained with picrosirius red (Abcam AB246832) according to manufacturer’s protocol and imaged using a Zeiss Axioscope 5 polarized light microscope, a 40X objective, and an AxioCam 305 color camera with 12-bit depth. The L4 vertebrae were analyzed, and five fields of view were captured per vertebra. To ensure reproducibility of the images, samples were Koehler illuminated, polarizers were crossed, the camera was white balanced, and all samples were collected at the same exposure and light settings. Czi images were converted to tif files and quantified in ImageJ in accordance with prior publications ^(17,18)^.

### Serum CTx

Blood samples were obtained from 2-month-old mice by retro-orbital collection, placed in yellow-top serum separator (BD Microtainer) tubes and incubated at room temperature for 30 minutes. Serum was separated by centrifuging the whole blood at 5000 rpm for 5 minutes. The serum was snap-frozen and stored at –80°C. The bone resorption marker C-terminal telopeptide of type I collagen (CTX-1) was measured in serum using Mouse CTx-1 ELISA kit (LSBio) according to the manufacturer’s instructions.

### Electron microscopy

Cortical bone coupons from the mid-diaphyseal region were sectioned using a surgical blade. Specimens were either sectioned longitudinally or transversely to the long axis and then air-dried for 24 h. Samples were mounted on carbon adhesive tabs to minimize charging. Samples were not prepared with a conductive coating. Secondary electron imaging was performed using a Quanta 650 FEG SEM (FEI; Thermo Fisher Scientific) under high vacuum at 10 kV accelerating voltage, spot size 5.0, working distance 10 mm, and magnifications of 100–1000× (dwell time 10 µs). For backscattered electron imaging, samples were sequentially dehydrated in graded ethanol (10–100%). Back-scattered electron images were acquired using a solid-state backscatter detector under high vacuum at spot sizes of 3.5–4.5, working distance 10 mm, and magnifications of 100–1000× (dwell time 5 µs).

### Raman spectroscopy

Following biomechanical testing, Raman spectra of broken femora were acquired using an inVia^TM^ confocal Raman microscope (Renishaw, Gloucestershire, England). In brief, the proximal half of each broken femur was rehydrated in phosphate-buffered saline (PBS) before being mounted under the microscope and positioned horizontally. Thirty milliwatts of 785 nm laser light were focused onto the cortical bone of the femur in the midshaft region, ∼ 2 mm away from the breaking point to avoid the cracks formed during biomechanical testing. The scattered Raman signals were collected through a Leica N PLAN L50X/0.50 objective. Measurements consisting of three accumulations of 10 seconds exposure were acquired for each femur. Raman spectra were analyzed using custom written MATLAB scripts. For the removal of residual fluorescence, a baseline subtraction algorithm utilizing modified 5^th^ order polynomial fitting was applied to all Raman spectra. Selective Raman peaks which are attributed to minerals and proteins in bone were identified and extracted in the analysis. These include Raman peaks for proline (856 cm^−1^ and 917 cm^−1^), phosphate ν1 (960 cm^−1^), and carbonate (1070 cm^−1^). Three Raman compositional parameters were further calculated as following: (1) collagen mineralization as the peak ratios of phosphate ν1/proline 856: This Raman parameter and phosphate ν2/amide III have been reported least sensitive to the polarization of the Raman instrument and thus are truly reflective of tissue composition ^(19–22)^, (2) type B carbonate substitution level, determined by the peak ratios of carbonate/phosphate ν1, (3) collagen content, calculated as the peak ratios of proline 917/amide I.

### Thermogravimetric analysis

Thermogravimetric analysis (TGA) was performed on isolated cortical bone shafts using a TGA 550 system (TA Instruments, New Castle, DE, USA). Bones stored at −20 °C were thawed at room temperature while wrapped in PBS-soaked gauze. After removal of proximal and distal ends and flushing of marrow, cortical shafts were blotted dry to remove surface moisture and placed in platinum pans for analysis. Mass loss was recorded while heating from room temperature to 900 °C at a rate of 5 °C/min under nitrogen atmosphere. Nitrogen purge flow rates were 60 mL/min for the sample purge and 40 mL/min for the balance purge. TGA data were analyzed using OriginPro software (OriginLab Corporation, Northampton, MA, USA). Percent mass loss as a function of temperature and its first derivative (DTG curve) were calculated to identify thermal transitions. Peak temperatures and mass loss associated with distinct decomposition stages were quantified from DTG maxima. Specifically, mass loss regions corresponding to water, organic matrix, and mineral phases were identified based on characteristic temperature ranges^(23,24)^.

### RNA sequencing (RNA-seq)

Total RNA was collected from 2-month-old *Copb2*^+/-^ mouse bones. Snap-frozen femurs were flushed of bone marrow and pulverized in TRIzol reagent (Invitrogen) using TissueLyser (Qiagen), followed by phenol-chloroform purification. Purified RNA was subjected to mRNA-based library preparation and sequencing (Azenta Life Sciences). Between 25.5 and 34 million 150bp paired-end reads were generated for each sample. Quality was checked using FastQC v0.12.1 (https://www.bioinformatics.babraham.ac.uk/projects/fastqc/), and adapters were trimmed using Fastp^(25)^. Reads were aligned using STAR v2.7.11b^(26)^ to the GRCm39 primary assembly, and quantification was performed using RSEM v1.3.3^(27)^ and the GRCm39 transcriptome reference. TMM normalization, clustering, and differential gene expression analysis were performed using edgeR^(28)^, and significance was determined as adjusted p-value <0.05. Gene Set Enrichment Analysis (GSEA) was performed using GSEA v4.3.3^(29)^ with gene-set permutation, using raw count tables generated by RSEM and GSEA’s pre-processing recommendations. Differentially expressed genes (DEGs) with FDR < 0.05 were passed to GO analysis with BiNGO ^(30)^, using the ontology file (.obo) and annotation file (.gaf) from the GO website (2025-02-06 release).

### Comparative RNA-seq

After searching for bulk RNA-seq of OI mouse models on the Gene Expression Omnibus (GEO), datasets from Zimmerman et al 2019^(31)^ (*oim/oim* and *Crtap*^-/-^ mice, BioProject PRJNA647367) and Busschers et al 2025^(32)^ (*Col1a1^+/-^* mice, BioProject PRJNA1244703) were chosen for comparison. To control for differences in processing and analysis, raw fastq files were downloaded from the Sequence Read Archive (SRA) and processed with the same software pipeline used for our *Copb2^+/-^* samples (with minor adjustments for differing read lengths and paired vs. single-end reads). edgeR was used to generate DEGs and enriched pathways for each mouse model compared to its corresponding control. DEGs and pathways were then overlapped between mouse models.

### Statistical analysis

Unpaired two-tailed t test was used to compare samples. Statistical significance was determined as p value that is equal to, or less than 0.05. All statistical analyses were performed using GraphPad Prism.

## Results

### Copb2^+/-^ mice exhibit reduced bone strength

The *Copb2*^+/-^ mouse model was previously generated to characterize the consequences of COPB2 depletion on skeletal development^(16)^. Homozygosity of the *Copb2* null allele resulted in embryonic lethality, while *Copb2* haploinsufficiency was associated with low bone mass, as reflected by micro-CT analysis^(16)^. To assess bone strength in the haploinsufficient mouse model, we performed biomechanical testing via three-point bending in *Copb2*^+/-^ female femurs. This analysis demonstrated decreased ultimate load and reduced stiffness in *Copb2^+/-^* bones compared to wild-type littermates (**Figure 1**). However, the ultimate strength and elastic modulus were not significantly different, suggesting that the reduced strength in *Copb2*^+/-^ femurs was mainly driven by the lower bone mass and smaller cross-sectional area (**Figure 1, Supplementary Table 1**). Plastic displacement showed a trend of increase, suggesting increased ductility, although this did not reach statistical significance. Thus, although *Copb2*^+/-^ femurs were mechanically weaker than wild-type bones, this weakness was not accompanied by increased brittleness. This contrasts it with other forms of bone fragility like OI, which displays markedly increased stiffness^(33)^.

**Figure 1.**
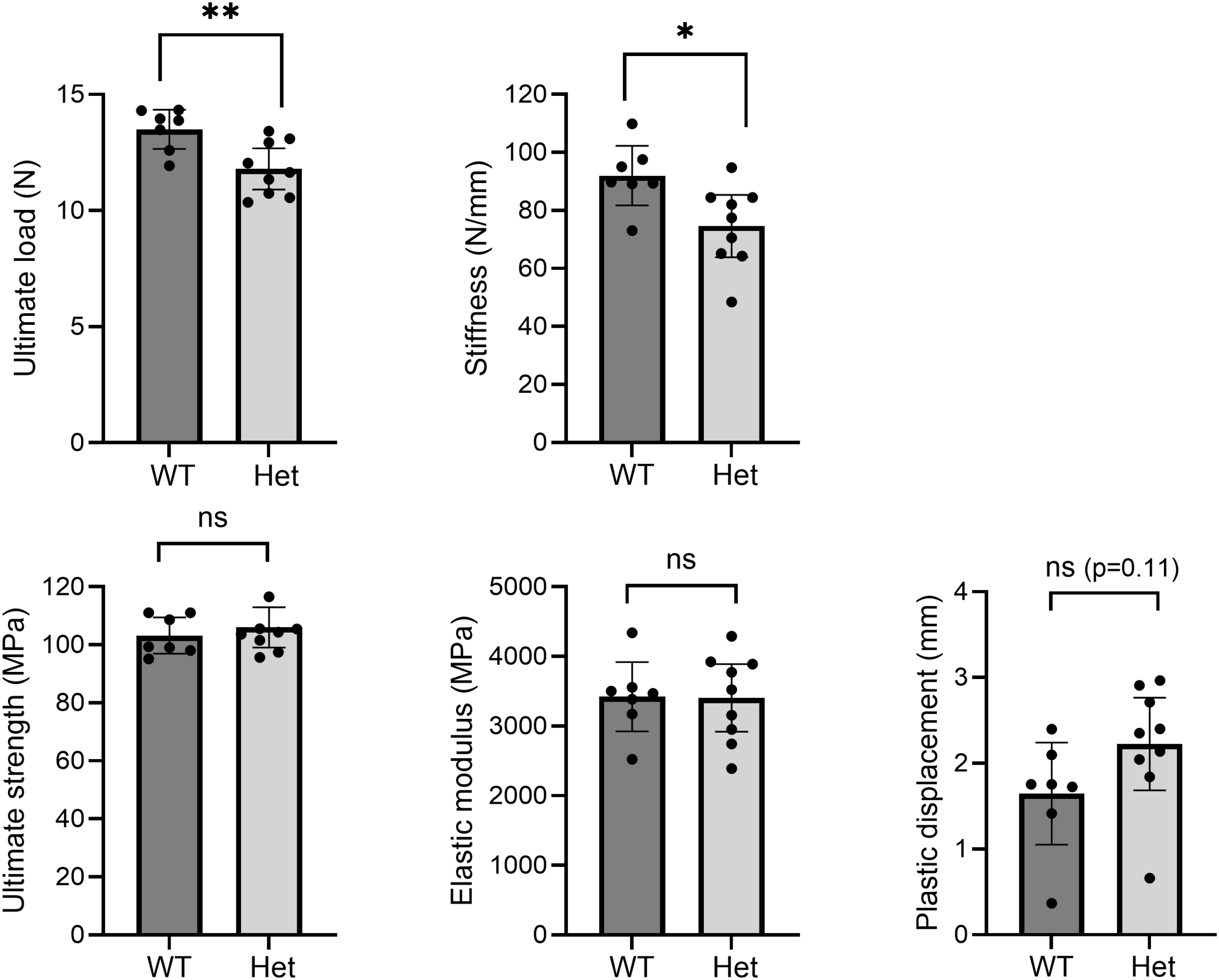
*Copb2*^+/-^ mouse bones demonstrate reduced mechanical strength but not increased brittleness. Biomechanical parameters were assessed using 3-point bending test in *Copb2*^+/-^ (Het, n=9) bones compared to littermate controls (WT, n=7). Ultimate load and stiffness were reduced in the mutant bones, while intrinsic parameters were not significantly different (**p<.01, *p<.05, ns=not significant).

### Copb2 haploinsufficiency is not associated with altered osteoblast or osteoclast activity

To understand the effect of *Copb2* haploinsufficiency on osteoblast maturation and function, we performed histomorphometric analysis in L4 vertebrae of 2-month-old female mice. This analysis did not reveal significant differences in osteoblast numbers (normalized to bone surface) or in the bone formation and mineralization rates between *Copb2^+/-^* mice and wild-type littermates (**Figure 2A, 2B**). Next, we used TRAP (Tartrate-resistant acid phosphatase) staining to assess osteoclast numbers, and no significant differences in osteoclast number were observed (**Figure 2B**). Osteoclast activity, which was studied via measurement of serum carboxy-terminal collagen crosslinks level (CTX) using ELISA, was also similar between *Copb2^+/-^* mice and littermate controls (**Figure 2C**). Together, these data suggest normal abundance and grossly normal function of osteoblasts and osteoclasts.

**Figure 2.**
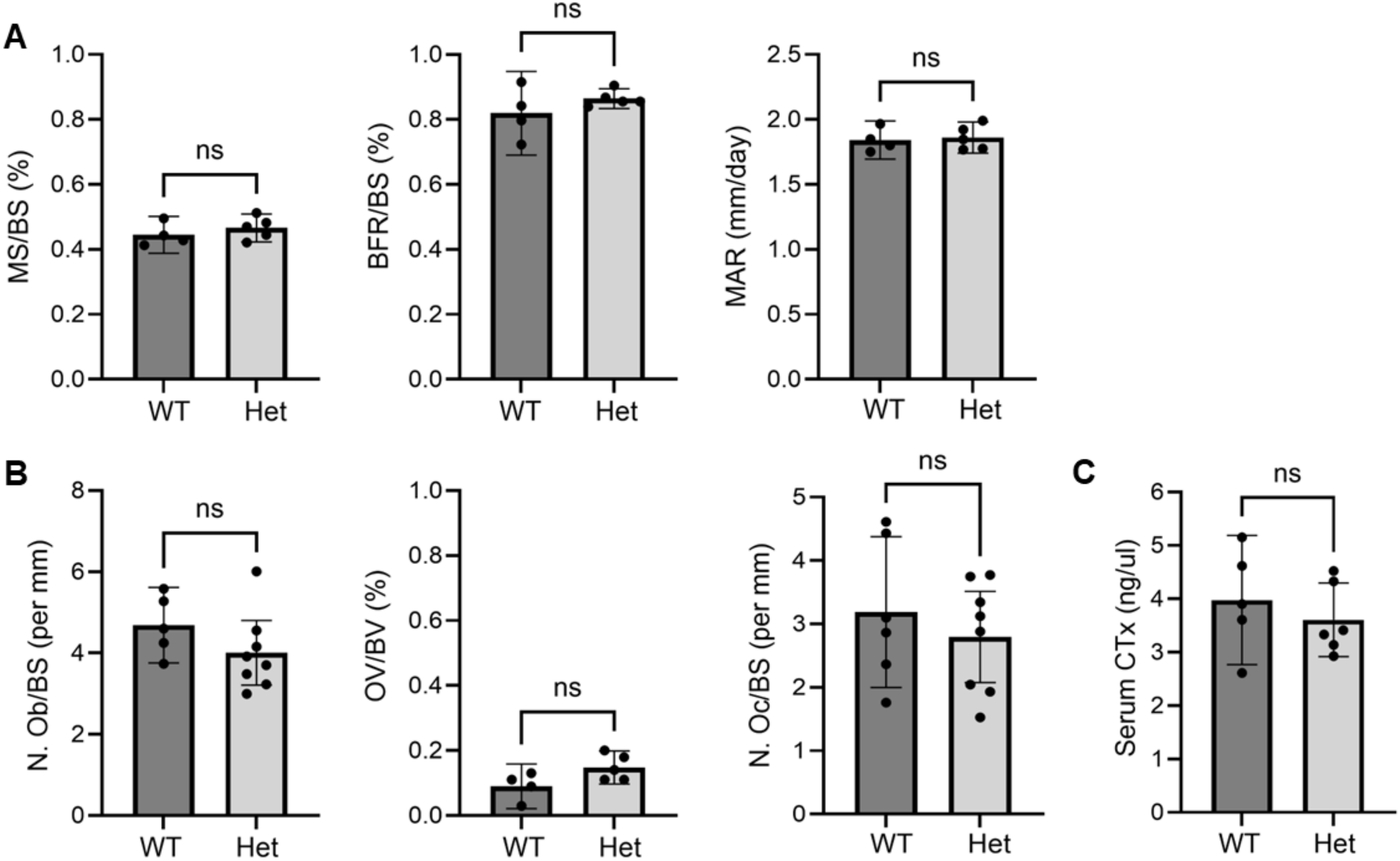
Bone formation and resorption rates are not significantly altered in *Copb2*^+/-^ mice. (A) Bone histomorphometry of spine (L4 vertebrae) in *Copb2^+/-^* (Het, n=5) and wild type littermates (WT, n=4) did not show significant differences in mineralized surface (MS/BS, normalized to bone surface), bone formation rate (BFR/BS, normalized to bone surface), mineralization apposition rate (MAR) and osteoid volume (OV/BV, normalized to bone volume). The osteoblast numbers (N.Ob/BS, normalized to bone surface) were not significantly different between mutant mice (n=7) and littermate controls (n=4). (B) TRAP staining did not show significant differences in osteoclast numbers (N. Oc/BS, normalized to bone surface, n=6-8 per genotype). (C) Measurement of serum CTX by ELISA is also consistent with similar bone resorption between mutants and controls (n=4-5 per genotype). ns= not significant.

### ECM composition and organization is altered in Copb2^+/-^ bones

To evaluate ECM properties in *Copb2* haploinsufficiency, we first performed Raman spectroscopy in *Copb2*^+/-^ femur midshafts. This analysis showed decreased collagen content in mutant femurs compared to wild-type littermates (**Figure 3A**), as would be expected given the collagen secretion defect. *Copb2*^+/-^ mutant bones exhibited hypomineralization, evident by reduced mineral to collagen ratio. Carbonate substitution was not significantly different (**Figure 3A**), consistent with the findings from histomorphometry and indicating that COPB2 deficiency is not associated with high bone turnover rate. To understand how the changes in matrix composition might affect the chemical properties of bone, we conducted thermogravimetric analysis (TGA). This technique measures the loss of tissue weight during controlled heating as a reflection of material composition and thermal stability. TGA did not reveal gross differences in the water, organic matrix, or inorganic matrix content between *Copb2*^+/-^ and control femurs (**Supplementary Figure 1**). The temperature at maximum degradation for each phase (water, organic and inorganic) was not significantly different, indicating that there is not a gross change in the bone’s thermal stability. However, *Copb2*^+/-^ femurs displayed a significantly faster decomposition of the organic matrix (**Figure 3B-C**). In other materials, this behavior has been associated with increased homogeneity^(34,35)^. Next, polarized light microscopy and scanning electron microscopy (SEM) were used to assess ECM organization. Picrosirius red-stained mutant vertebrae showed similar percentages of red, yellow, and green birefringence, indicating no gross changes in collagen fiber organization (**Figure 3D**). SEM revealed an uneven matrix with a higher density of transcortical vessels (Volkmann’s canals) in *Copb2*^+/-^ mutant femurs (**Figure 3E**).

**Figure 3.**
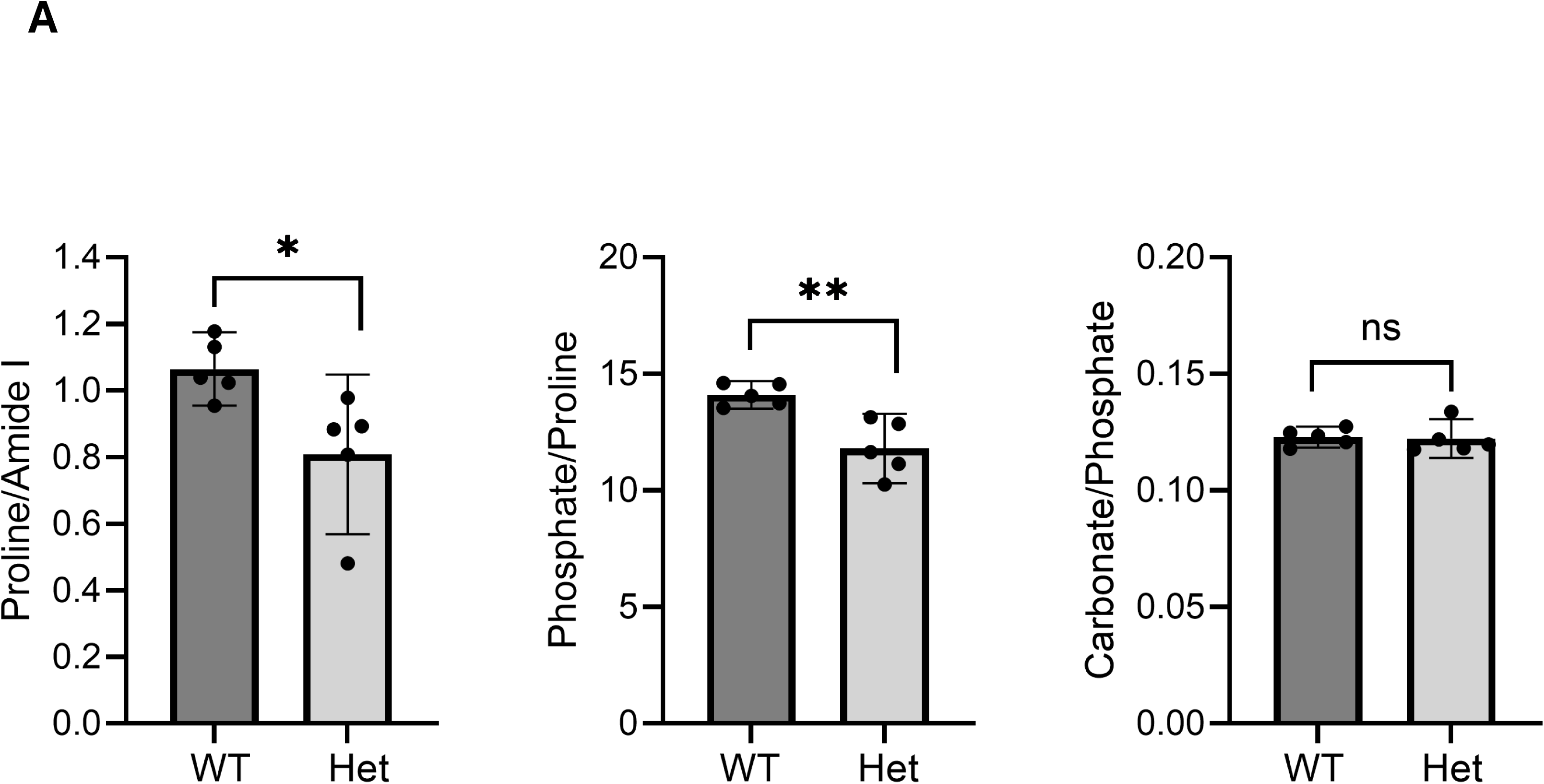
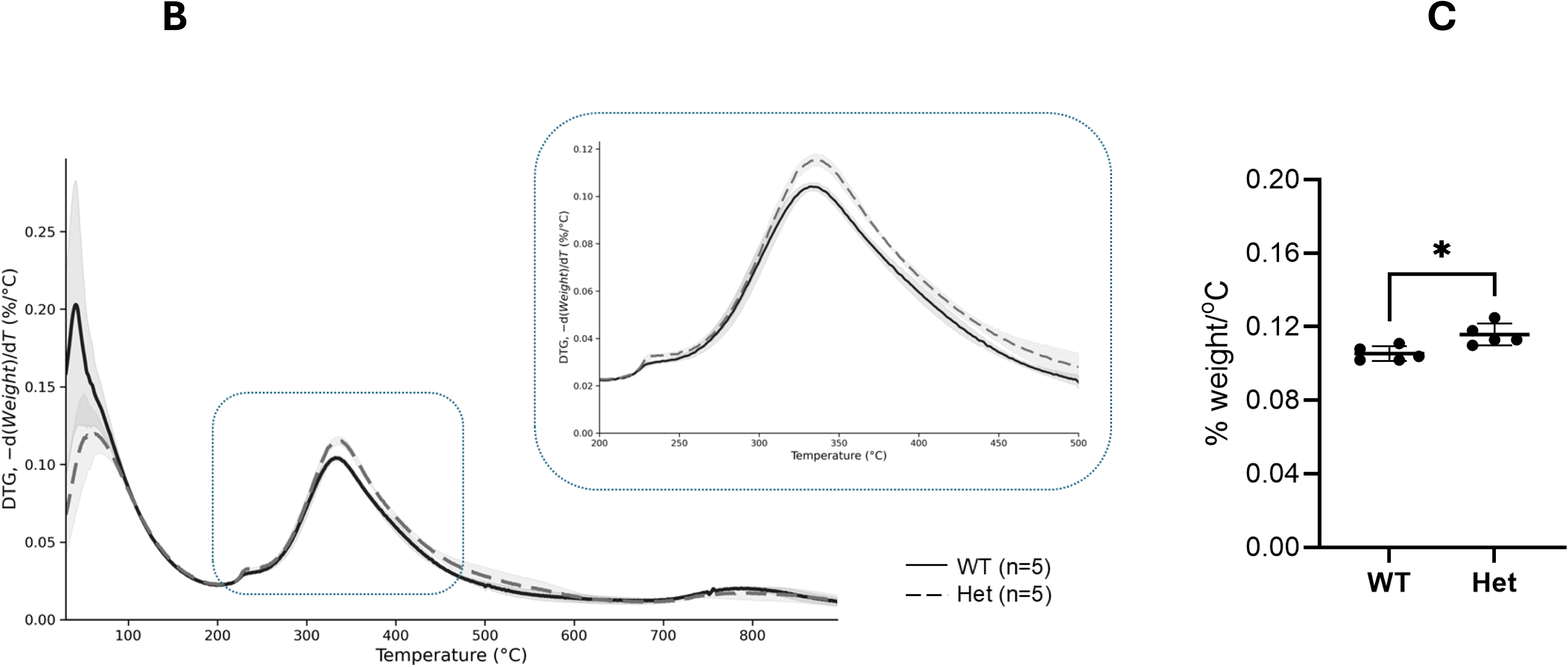
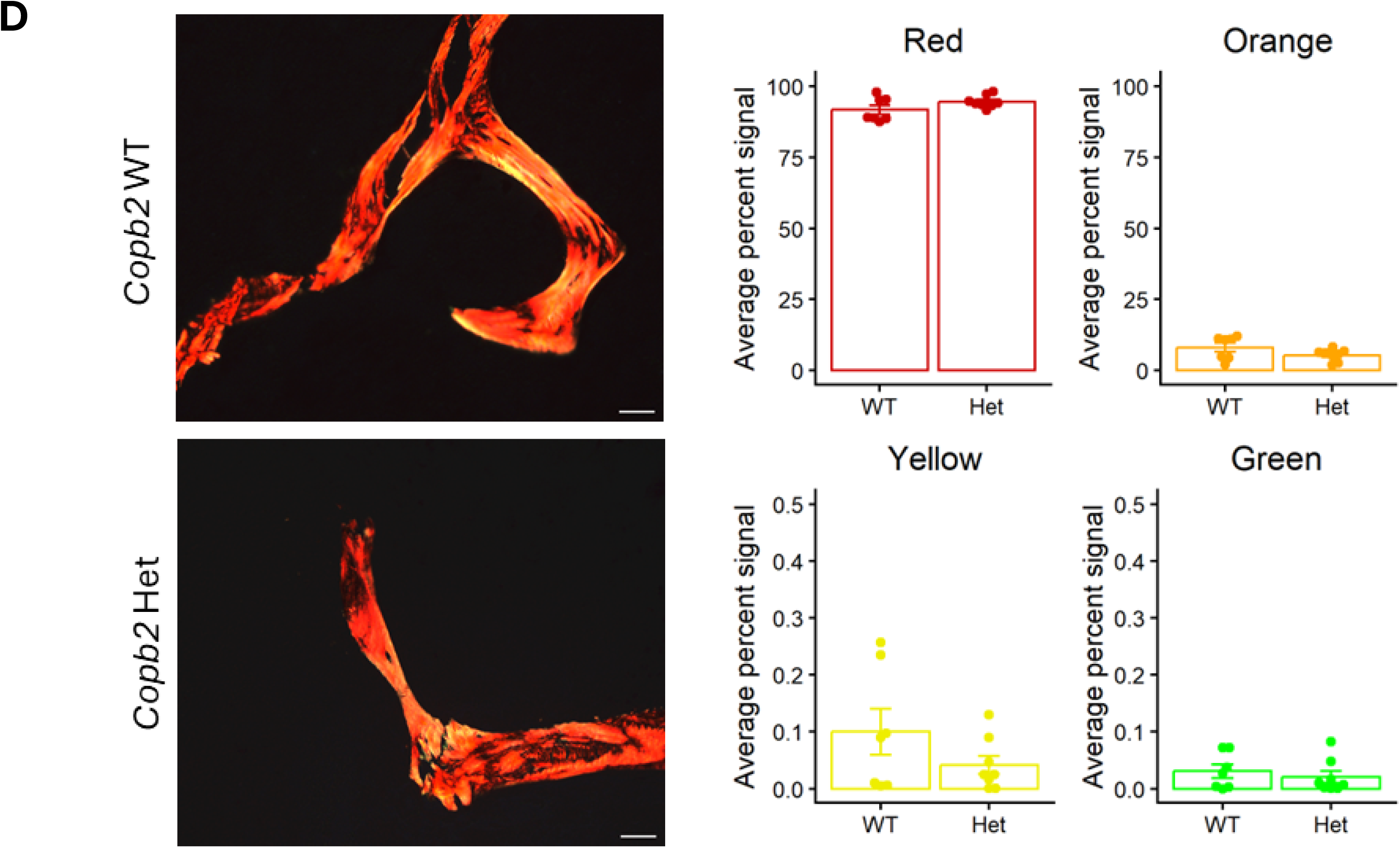
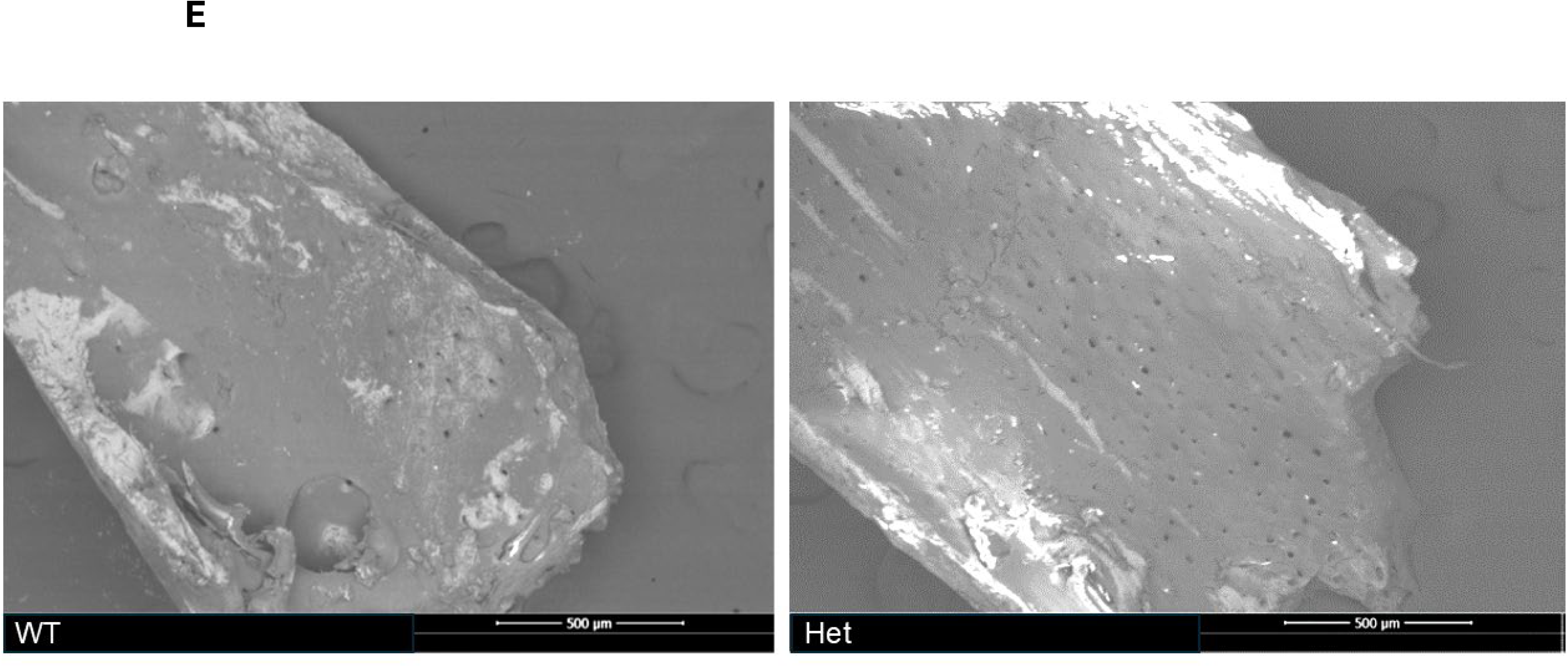
Extracellular matrix properties are altered in *Copb2*^+/-^ mice. (A) Raman spectroscopy of the femur midshaft from *Copb2*^+/-^ (Het) and wild-type littermates (WT) showed decreased collagen content (proline/amide I) and reduced mineralization-to-collagen ratio (phosphate/proline). The carbonate substitution (carbonate/phosphate) was not different between mutant and controls bones. (B) Mean derivative thermogravimetric (DTG) curves for cortical bone from wild-type (WT) and *Copb2*^+/−^ (Het) mice were calculated for each specimen as the negative first derivative of percent sample mass with respect to temperature, −d(weight)/dT, such that positive peaks indicate temperatures at which the rate of mass loss is greatest. Individual DTG curves were smoothed using the same processing parameters before group averaging. Solid and dashed lines represent group means, and shaded regions indicate SEM. The principal DTG transitions correspond broadly to water-associated mass loss at lower temperatures, organic-matrix decomposition at intermediate temperatures (magnified in insert), and high-temperature mineral-associated mass loss. (C) *Copb2*^+/-^ bones showed faster decomposition kinetics, as reflected by significantly higher DTG peak heights. For all studies, n=5 samples were used per group, *p < 0.05, **p < 0.01, ns= not significant. (D) Representative image of picrosirius red birefringence in L4 vertebrae of 2-month-old *Copb2*^+/-^ mice (Het) and littermate controls (WT) shows no gross differences (scale bar=25 um). The signal for different hues was quantified as described in Methods (n=7-8 vertebrae per genotype, n=5 fields per vertebrae); no significant difference was observed between WT and Het samples. (E) Electron microscopy imaging of femurs (x100 magnification), showing uneven matrix and abundant transcortical vessels in *Copb2*^+/-^ bone (Het) compared to control (WT).

### Copb2^+/-^ mice share transcriptional signatures with OI models

To study the molecular changes downstream of the ECM pathology in *Copb2* haploinsufficiency, we performed bulk RNA sequencing (RNA-seq) analysis in femurs from 2-month-old female *Copb2*^+/-^ mice and wild type littermates. We identified 146 differentially expressed genes (**Figure 4A**), with samples primarily grouped by genotype in clustering and multi-dimensional scaling analyses (**Supplementary Figure 3**). As expected, mutant mice show approximately 40% reduced abundance of *Copb2* transcripts compared to wild-type littermates, consistent with haploinsufficiency and the reduced protein amount observed previously^(16)^. Gene ontology (GO) analysis showed significant enrichment of pathways such as collagen fibril organization, ossification, and extracellular matrix organization in the mutant mice (**Figure 4B**). GSEA analysis showed mutants were enriched in the pathway “Protein Secretion”, as expected for this secretory pathway disorder (**Figure 4C**). GSEA analysis additionally showed enrichment of pathways involved in SMAD binding and TGF-beta (TGFβ) signaling (**Figure 4C**), which have been implicated in the pathogenesis of OI. Therefore, we compared the transcriptomic changes in our *Copb2*^+/-^ mouse model to those previously reported in the *Col1a1^+/-^*(*^32^*), *oim/oim* and *Crtap^-/-^* (*^31^*) mouse models of OI. These models were chosen as they represent primarily collagen-driven models of OI and demonstrate a range of disease severity. To minimize differences due to different RNA-seq analysis pipelines, published raw data was processed in the same analysis pipeline as the *Copb2^+/-^* mouse data. Pathway analysis was performed for each mutant model compared to its respective control, and pathways enriched in mutants were then overlapped. This analysis identified shared disrupted pathways between *Copb2-*related osteoporosis and OI (**Figure 4D and Supplementary Table 2**), including epithelial-mesenchymal transition and angiogenesis, both driven by collagen and extracellular matrix genes. Additionally, the TGFβ signaling pathway showed enrichment in *Copb2*^+/-^, *Crtap*^-/-^, and *Col1a1*^+/-^ mouse models. This suggests the possibility of a common pathogenic mechanism underlying the bone fragility in these disorders, despite their genetic and phenotypic heterogeneity.

**Figure 4:**
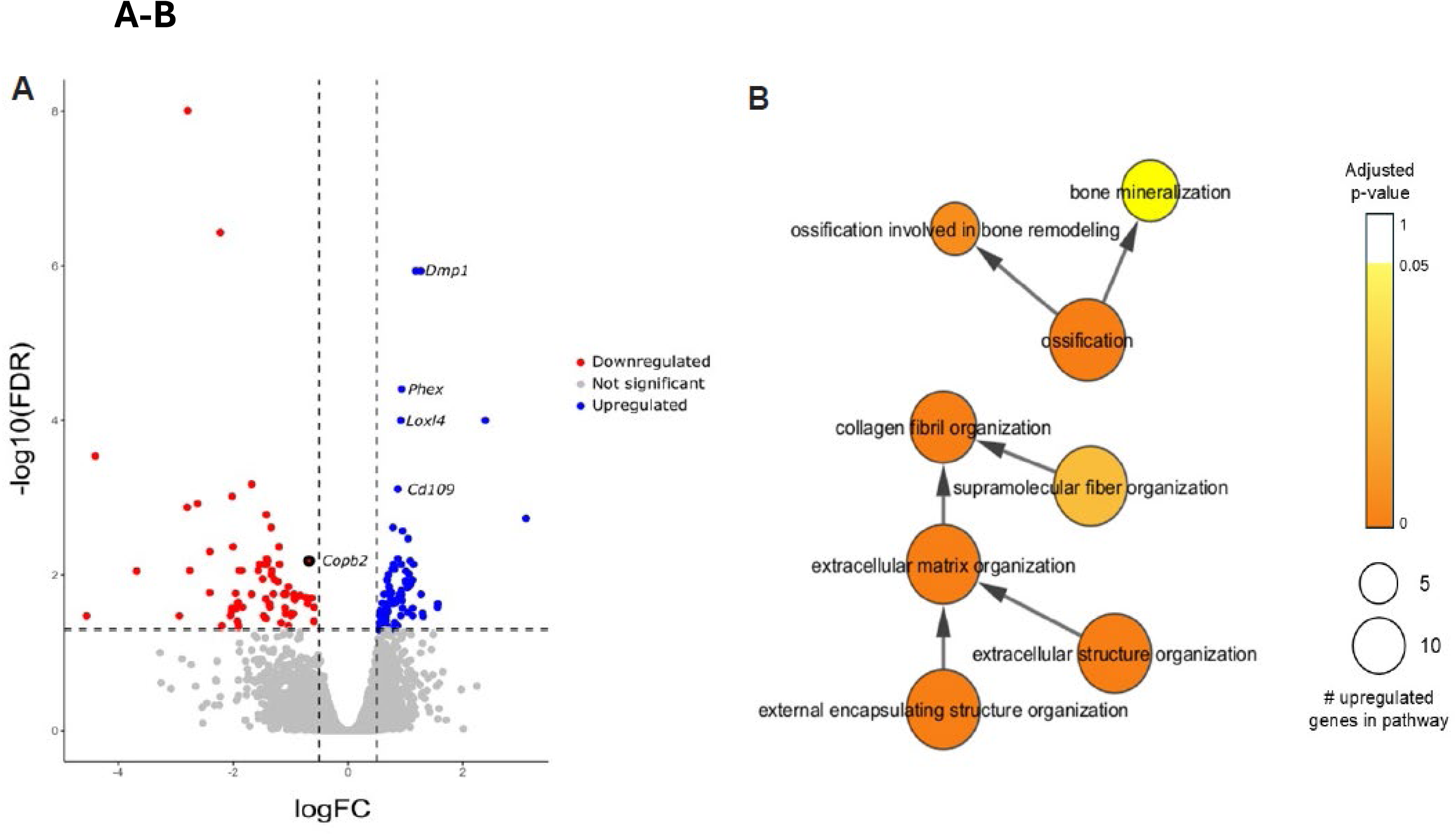
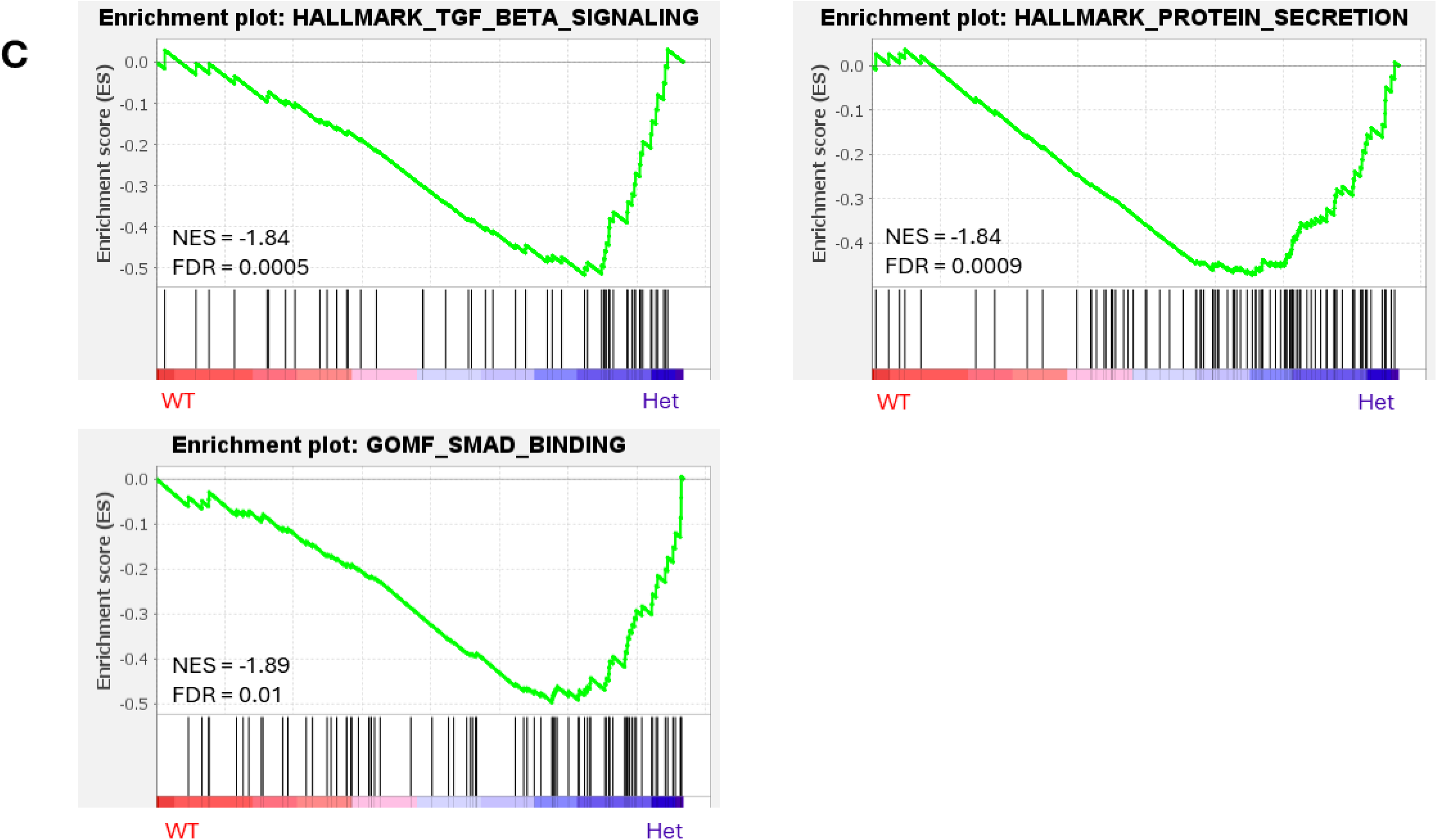
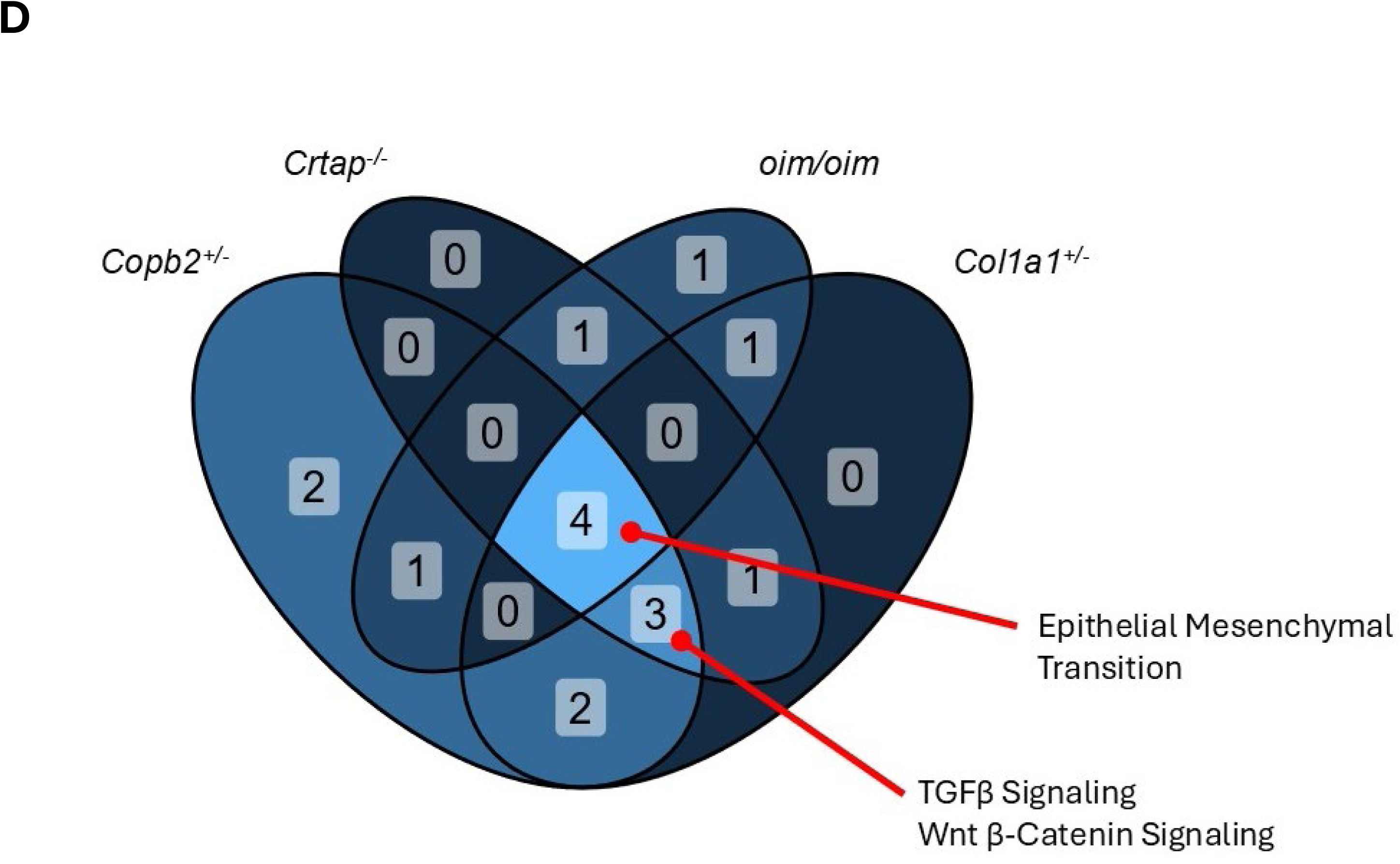
Transcriptomic alterations in *Copb2*^+/-^ mice suggest similarities with mouse models of osteogenesis imperfecta. (A) Volcano plot depicting the 146 significantly differentially expressed genes. *Copb2* is outlined in black, showing ∼40% reduction in abundance. Reference lines are at +/-0.5 log2-fold change (log2FC) and false discovery rate (FDR)<.05. (B) Cytoscape representation of BiNGO results for GO analysis, using the GO Biological Processes set. Arrows indicate parent/child relationships between pathways. Pathways with adjusted p-value of <0.05 are colored orange, with darker orange indicating higher significance. The size of the bubble indicates the number of genes within that pathway. Pathways enriched in *Copb2*^+/-^ mice include collagen fibril organization (p=2E-5), ossification (p=5E-5), and extracellular matrix organization (p=1E-4). (C) Gene Set Enrichment Analysis (GSEA) identified enrichment in genes involved in protein secretion, as well as in TGFβ signaling and SMAD binding, potentially indicating dysregulation of TGFβ signaling in *Copb2*^+/-^ mice. (D) Overlap of significantly upregulated Hallmark pathways identified in *Copb2*^+/-^ mice versus upregulated pathways identified in *Col1a1*^+/-^, oim/oim, and *Crtap*^-/-^ mouse models of osteogenesis imperfecta. Data were obtained from GEO and processed using the same analysis pipeline.

## Discussion

COPB2 is an essential subunit of the COPI coatomer, which is involved in retrograde transport from the Golgi to the ER^(9–12)^ and contributes to anterograde ER-Golgi trafficking^(11,13,36)^. Heterozygous pathogenic variants in *COPB2* have been previously associated with juvenile osteoporosis and recurrent fractures^(16)^. Subsequently, the *Copb2*^+/-^ haploinsufficient mouse model was found to recapitulate the low bone mass that is seen in humans with loss-of-function variants in this gene^(16)^. To better understand the effects of COPB2 deficiency on the skeletal system, and to compare its phenotypic consequences to mouse models of other genetic forms of bone fragility, we further interrogated the *Copb2*^+/-^ mouse model. As prior studies pointed to a role of *Copb2* in collagen trafficking^(16)^, we paid special attention to the downstream effects this may have on bone strength, ECM organization, and matrix composition.

We observed decreased ultimate load in *Copb2*^+/-^ femurs, which aligns with the low bone mass of these mice and the recurrent fractures seen in individuals with heterozygous variants in the gene. Additionally, bone stiffness was decreased, a finding also noted in an ovariectomized mouse model of osteoporosis^(37)^. Raman spectroscopy showed that mineralization (normalized to collagen) was also decreased, which is consistent with the reduced stiffness^(38)^. The decreased mineralization is unlikely to be caused by high bone turnover, as histomorphometric analyses showed no difference in osteoblasts and osteoclasts abundance or activity, and carbonate substitution was unchanged.

The composition of the organic matrix was also altered, as Raman spectroscopy detected decreased collagen content in mutants. Further, TGA revealed a faster decomposition rate for the organic matrix, potentially associated with a more homogeneous matrix^(34,35)^; however, more studies are needed to confirm the significance of this finding. Despite these observed compositional changes, TGA did not detect differences in the relative abundance of water, organic, or inorganic fractions between mutants and controls. This apparent discrepancy likely reflects differences in what the two techniques measure. Raman spectroscopy provides molecularly specific information about collagen and mineral-associated vibrational signatures, whereas the broad organic mass-loss region measured by TGA represents the combined thermal decomposition of collagen and other organic constituents of bone^(39,40)^. Accordingly, relatively subtle changes in collagen composition or organization may alter Raman spectra or the kinetics of thermal decomposition in TGA without producing a detectable change in the total organic mass fraction. Accordingly, prior studies have found little to no changes in TGA-derived mass fractions from mouse and human models of skeletal disease^(40–42)^.

The organization of the bone matrix was altered in *Copb2*^+/-^ mice, which showed disfigured, abundant transcortical vessels (TCVs). TCVs are vascular canals that run transversely from endosteum to periosteum^(43)^. TCVs have been described in rodents, which lack the Haversian canals present in larger mammals; however, they are analogous to Volkmann’s canals in humans^(44)^. Some reports suggest that TCVs in rodents are sites of higher effective strain, and that increased canal volume density is a significant predictor of the fraction of failed elements under compression^(45)^ and of the number of microcracks developed during compression^(46)^. A similar finding was reported in *oim/oim* mice, which were found to have an increased number of cortical canals associated with higher effective strain^(47)^. However, more research is necessary to confirm the magnitude and significance of vascular changes in the *Copb2*^+/-^ model.

*COPB2*-related osteoporosis shares phenotypic overlap with OI, including the low bone mass and recurrent fractures. Indeed, some individuals with *COPB2*-related osteoporosis initially had genetic testing for OI-related genes before their variants in *COPB2* were identified^(16)^. Notably, this work identifies key differences between *COPB2*-related osteoporosis and osteogenesis imperfecta. Although both conditions present with low bone mass, OI is characterized by high bone turnover, brittleness, and increased stiffness. In contrast, the *Copb2*^+/-^ model showed no change in bone turnover, a trend towards decreased brittleness (i.e. increased post-yield displacement), and decreased stiffness. OI also displays hypermineralization, which is thought to stem from quantitative or qualitative defects in collagen that cause increased mineral nucleation sites^(48)^. Although we see decreased collagen content in the *Copb2*^+/-^ mouse that mirrors classic models of OI, *Copb2*^+/-^ bone displays decreased mineral content. This discrepancy may reflect the underlying secretory defect in *COPB2* haploinsufficiency, which has been shown to delay collagen trafficking^(16)^ and may also impair secretion of matrix vesicles containing calcium phosphate.

Despite these differences, we found that mouse models of OI share transcriptional similarities with *Copb2*^+/-^ mice, including enrichment of pathways involving TGFβ and SMAD signaling. TGFβ signaling is known to be regulated by matrix composition^(49,50)^ and has previously been shown to be a driver of low bone mass in OI^(51,52)^. Interestingly, activated TGFβ has also been implicated in the pathogenesis of geroderma osteodysplastica, a secretory pathway disorder caused by loss of GORAB, a COPI scaffold protein^(53,54)^. This disorder similarly displays bone fragility, and mouse models indicate compositional and organizational alterations of the bone matrix. Overall, these results support the idea that distinct upstream genetic causes that lead to disruption of proper bone matrix formation may converge on TGFβ signaling as a downstream mechanism. However, more studies are needed to confirm if this is a causative mechanism in *COPB2*-related osteoporosis.

This study has a few important limitations. First, all experiments were performed in female mice. This approach was taken because prior studies showed a larger effect on bone mass in female mice^(16)^, although low bone mass was observed in both sexes. Second, the skeletal phenotype of *Copb2*^+/-^ mice is relatively mild compared to other genetic models of bone disease. Combined with the inherent variability of many skeletal assays, this may limit our ability to detect more subtle defects in bone formation or mineralization. Therefore, the absence of statistically significant differences in some analyses should not necessarily be interpreted as evidence that COPB2 is not involved in those biological processes, particularly since this model represents partial rather than complete loss of function. Finally, the mouse model is germline haploinsufficient, meaning we cannot discern which cell types are driving the effects on the skeletal system. A conditional mouse model would be an informative next step to help determine the relative contribution of different cell types and rule out effects of other organ systems.

In summary, we report characteristics of the *Copb2*^+/-^ mouse model that shed light on the role of *Copb2* in bone development. Bone strength and stiffness are decreased in this model. Bone composition is also altered, as Raman spectroscopy shows hypomineralization and decreased collagen content in cortical bone, which aligns well with the collagen trafficking defect reported in previous studies of *Copb2*-deficient cells and zebrafish. Bone organization is disrupted at the microscale level, evidenced by alterations in transcortical vessel density, and this disruption is manifested in transcriptomic changes in genes involved in collagen fibril organization and ossification. Finally, we find transcriptional signatures of TGFβ signaling that are shared with OI models, supporting that matrix dysregulation of different etiologies may converge on similar downstream pathways. This study expands our knowledge of the effect of protein trafficking defects on the mechanical properties, composition, and overall quality of bone.

## Acknowledgements

RM is supported through NIH/NICHD K08HD108381. AH was supported by NIH/NIGMS 5T32GM139534 and 2T32GM13655. RS was supported by NSF-CAREER 2542958. We thank Jason Kirk, Director of the Optical Imaging and Vital Microscopy Core at Baylor College of Medicine, for his technical assistance with polarized light microscopy. The content of this manuscript is solely the responsibility of the authors and does not necessarily represent the official views of the National Institutes of Health.

