## supplemental data for "Altered matrix properties in *Copb2^+/-^* mouse model of juvenile osteoporosis"

### Supplementary Figure 1: Thermogravimetric analysis in *Copb2*$^{+/-}$ mouse femurs.

**A**

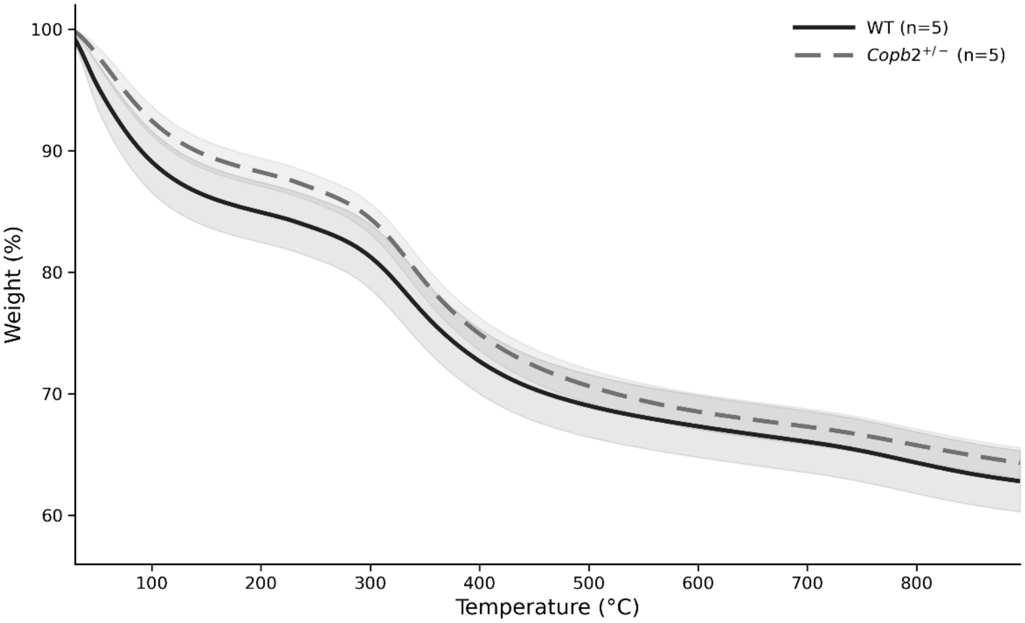


**B**

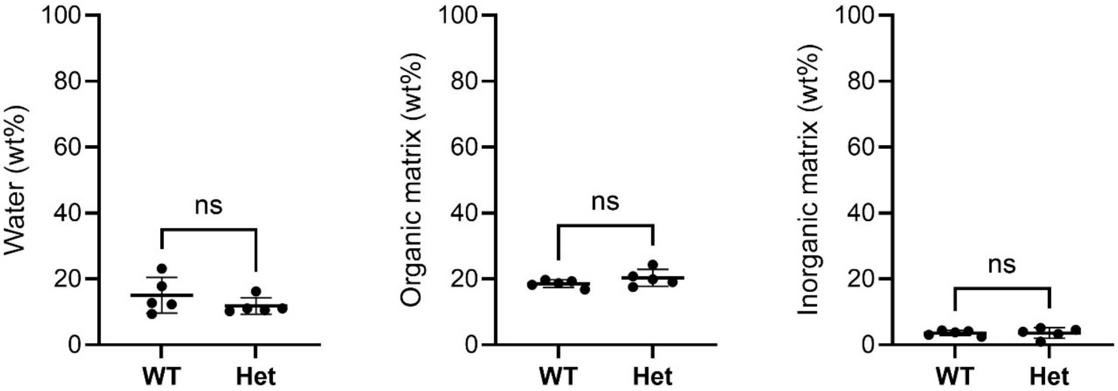


**C**

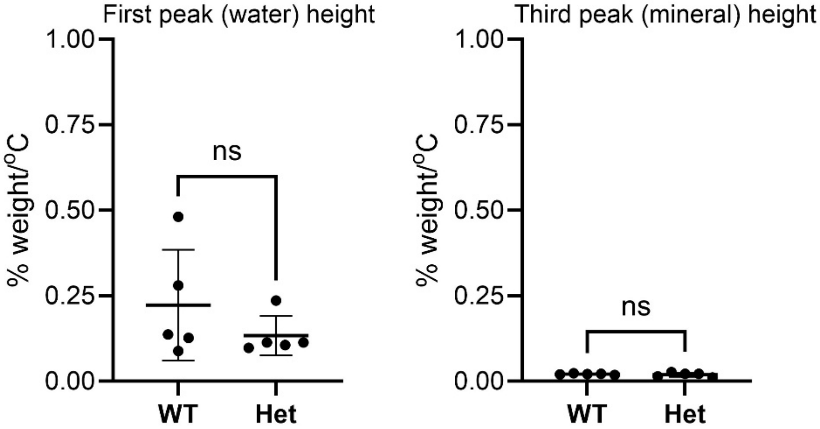

(A) Mean thermogravimetric analysis (TGA) curves showing percent sample mass remaining as a function of temperature for cortical bone from wild-type (WT) and *Copb2*$^{+/-}$ (Het) mice. Curves represent the group mean at each temperature, with shaded regions indicating SEM. (B) Percent mass loss over temperature regions corresponding to water-associated, organic-matrix, and high-temperature mineral-associated decomposition. (C) Derivative thermogravimetric (DTG) peak heights, representing the maximum rate of mass loss with increasing temperature, for the water-associated first peak and high-temperature mineral-associated third peak. Unlike the organic-matrix component (second DTG peak, Figure 3C), the maximum rates of water- and mineral-associated mass loss were not significantly different between mutants and controls. Analysis was performed on cortical bone from 2 months old female mice, n=5 per genotype. ns, not significant.

### Supplementary Figure 2: RNA sequencing analysis in *Copb2*$^{+/-}$ mouse femurs.

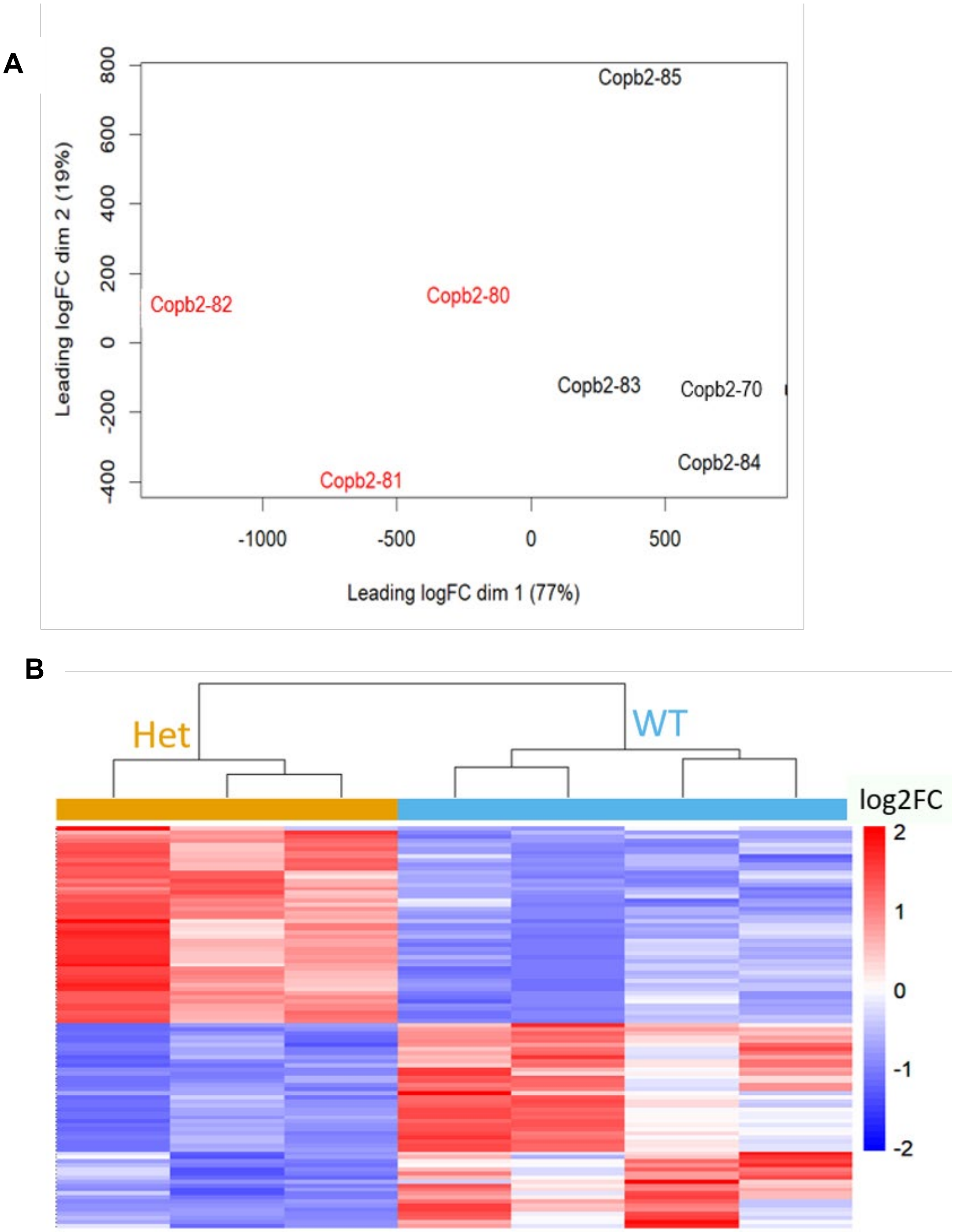



(A) Multidimensional scaling (MDS) plot showing grouping of samples by genotype. Black text indicates WT samples; red text indicates *Copb2*$^{+/-}$ (Het) samples. (B) Unsupervised clustering using the top 100 most differentially expressed genes, where each row is a gene and each column is a sample. This shows clear separation between the *Copb2*$^{+/-}$ (Het) and WT samples and high concordance within each genotype.

### Supplementary table 1: 3-point bending in *Copb2*$^{+/-}$ mouse femurs

| | Group | Mean | Std. Deviation | P value (t test) |
|---|---|---|---|---|
| **Ultimate Load (N)** | WT | 13.49 | 0.91 | 0.006 |
| | Het | 11.79 | 1.15 | |
| **Stiffness (N/mm)** | WT | 91.97 | 11.08 | 0.018 |
| | Het | 74.61 | 13.98 | |
| **Total Energy (N*mm)** | WT | 12.93 | 3.79 | 0.558 |
| | Het | 13.89 | 2.62 | |
| **Plastic Displacement (mm)** | WT | 1.64 | 0.64 | 0.111 |
| | Het | 2.22 | 0.70 | |
| **Ultimate Strength (MPa)** | WT | 103.18 | 6.78 | 0.498 |
| | Het | 106.03 | 9.02 | |
| **Elastic Modulus (MPa)** | WT | 3421.04 | 538.65 | 0.955 |
| | Het | 3403.76 | 629.86 | |
| **AP Diameter** | WT | 1.24 | 0.037 | 0.006 |
| | Het | 1.18 | 0.031 | |
| **CSMI** | WT | 0.12 | 0.009 | <0.0001 |
| | Het | 0.09 | 0.007 | |

Summary of results shown for 2 months old female *Copb2*$^{+/-}$ (Het, n=9) and wild type littermates (WT, n=7).
